# Detection of *Coccidioides* spp. on air filters installed on residential evaporative cooler intakes in the southern San Joaquin Valley, California

**DOI:** 10.64898/2026.12.07.772090

**Authors:** Molly T. Radosevich, Lisa I. Couper, Katryn Heine, Gina Solomon, Kelly Chen, Zhong-Min Wang, Jeff Wagner, Isabella Kaser, Mingyu Wang, Aditya Singh, Mohammad Heidarinejad, Brent Stephens, John W. Taylor, Justin V. Remais

## Abstract

Ambient air in the San Joaquin Valley (SJV), California, frequently exhibits high levels of a range of hazards, including criteria air pollutants, wildfire smoke, dust, and airborne pathogens. Residents who draw outdoor air through evaporative coolers to cool their homes may be at increased risk of exposure to ambient airborne hazards, including the fungal pathogen *Coccidioides immitis*, which is endemic to the region and causes coccidioidomycosis when inhaled. DNA was extracted from supplemental air filters installed on evaporative cooler intakes (average runtime of 514 hours; SD: 395 hours) and subjected to quantitative PCR (qPCR). *Coccidioides* DNA was detected on 19 of 21 filters (90.5%). No significant associations were detected between *Coccidioides* presence on filters or qPCR Ct values and total air volume drawn through the coolers or the mass of six soil-borne metals, though filters without detectable target DNA had among the lowest runtimes and air volumes. Our results show that aerosolized *Coccidioides* arthroconidia are present at the intake of common household evaporative cooling systems in the SJV. The potential protective benefit of installing filtration at evaporative cooler intakes for reducing household exposure to aerosolized *Coccidioides* warrants further investigation.

## Introduction

Coccidioidomycosis (also known as Valley fever) is a fungal disease caused by inhalation of aerosolized *Coccidioides* spp. spores, which are endemic to soils in arid regions of the Americas. In soil environments, *Coccidioides* spp. grow as networks of fungal hyphae that use decaying animal matter as a nutrient source.^1^ Under certain conditions, the fungus produces infectious arthroconidia (spores), which can be aerosolized when soils are disturbed. When inhaled, arthroconidia convert into an infectious spherule form, capable of causing disease.^2^ *Coccidioides* is found primarily in fugitive dust emitted from soils into ambient air, and occupations involving outdoor dirt and dust exposure are known to pose a higher risk of *Coccidioide*s infection.^3–5^

Coccidioidomycosis causes pneumonia-like symptoms that can last months,^5,6^ with 5-10% of cases developing chronic or severe disseminated infection, and 1% resulting in death.^7^ Approximately 10,000-20,000 incident cases are reported annually to the Centers for Disease Control and Prevention (with >95% occurring in California and Arizona).^8^ Most cases of coccidioidomycosis in California occur in the San Joaquin Valley (SJV) region, with Kern County alone documenting nearly one-third of all cases in the state in 2022 (totaling 2,407 reported cases in the county that year).^9^ Prior studies have recovered *Coccidioides* from soil and ambient air in the region,^10–13^ yet, apart from outbreaks, it is unclear where and when most cases of coccidioidomycosis are acquired, an ambiguity that limits the adoption of protective measures recommended by public health agencies.^14^

The potential for indoor exposure to *Coccidioides* in residential environments remains unknown. However, one characteristic of many buildings in hot, arid regions where *Coccidioides* spp. are found presents a plausible route of indoor exposure: evaporative coolers. Evaporative coolers move large volumes of outdoor air across moist pads, delivering the evaporatively cooled air into homes as a common, cost-saving alternative to air conditioning. Because evaporative coolers draw in largely unfiltered air from the outdoors,^15,16^ they may also introduce outdoor pollutants (including airborne pathogens) indoors. The present study is part of a larger investigation on the potential for do-it-yourself (DIY) attachment of air filters to reduce the migration of outdoor particulate matter (PM) through evaporative coolers and into homes of residents—particularly agricultural workers—in the SJV.^16–18^ Herein, we investigate whether *Coccidioides* spp. are detectable on the DIY filters that were installed on the outdoor air intakes of evaporative coolers serving these homes and investigate associations with evaporative cooler runtime, air volume, and the presence of metals associated with mineral dust.

## Materials and Methods

### Study sites and description of air filters

Between July–October 2023, researchers installed a variety of commercially available air filters on the outdoor air intakes of evaporative coolers attached to the exterior of the homes of study participants living in the cities of Arvin, Lamont, Bakersfield, Lost Hills, and Coalinga in the southern SJV (Figure 1).^17^ The filtration designs and installations were undertaken as part of the larger Filtration for Respiratory Exposure to wildfire Smoke from Swamp Cooler Air (FRESSCA) study^19^—a multi-organizational community health study designed to test a low-cost DIY solution preventing wildfire smoke infiltration into farmworkers’ homes.^17^ Filtration assemblies comprised of commercially available heating, ventilating, and air-conditioning (HVAC) filters with Minimum Efficiency Reporting Values (MERV) of 13 were directly attached to evaporative cooler intakes using bungee straps for temporary installation. The installation procedures were piloted and tested in 2022 to optimize evaporative cooler efficiency and particle removal (i.e., targeting at least 50% ambient PM_2.5_ removal upon first pass through the filter).^16^

For the duration of the 2023 intervention period leveraged herein, DIY filters were installed and evaporative coolers were operated per each household’s usage preference. Data were collected on home type (i.e., manufactured home, multi-unit building, or detached single-family home) and filter type (see details below and in Wang et al. 2026).^18^ After collection, filters from 21 households were stored in sealed plastic bags at ambient conditions until being subjected to chemical and molecular analyses. All filters were pleated with 10 cm (4-inch) depth, with dimensions of either 40-cm x 54-cm (16” x 25”) or 51-cm x 76-cm (20” x 30”), with the exception of one installation that used flat sheet media to cover an intake that was too obstructed for full filter installation (see Figure 1B). Subsamples of all 21 filters (one from each of 21 households; see Table 1) were analyzed for the presence of *Coccidioides* DNA, and 20 of the filters were used to determine accumulation of metals on filters over the study period. Four additional field controls (filters that were brought into the field wrapped in plastic packaging and left wrapped until subjected to chemical and molecular analysis) were analyzed alongside samples.

**Figure 1.**
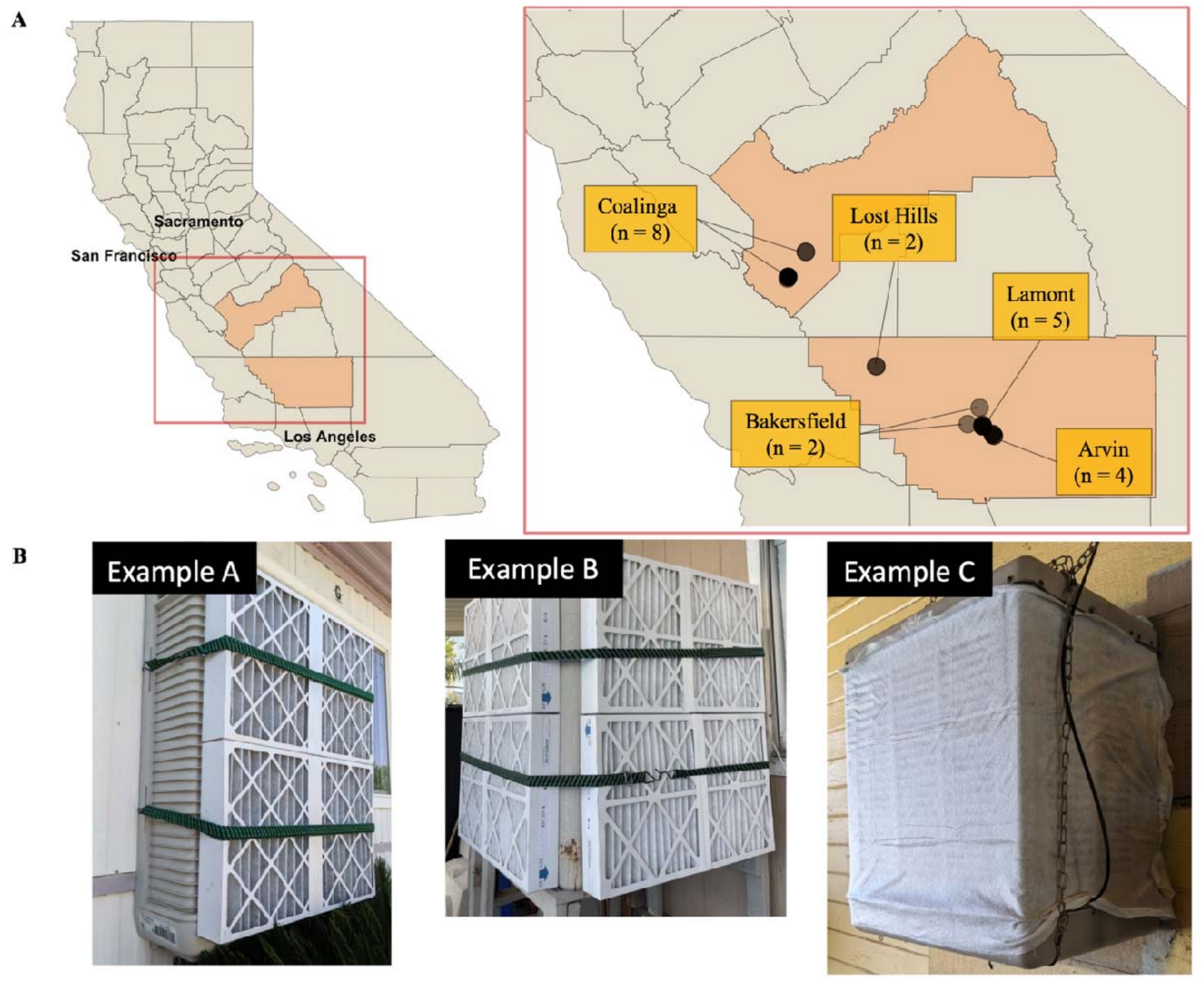
**(A)** Administrative map of California counties (left), with study region boxed and enlarged (right). Fresno and Kern counties, where the study took place, are colored in orange. Filter sample locations are shown in black circles. Yellow text boxes indicate which city the samples were collected in, and number of filters collected per city. **(B)** Examples of each size and type of filter used in the study demonstrating how filters were installed onto evaporative cooler intakes. Images in **(B)** provided by Tracking California FRESSCA project.^19^

### Analysis of Coccidioides spp. DNA on filters

Inside a biosafety cabinet, a subsample of filter material was removed from each filter and washed with a buffer of sterile 1X phosphate-buffered saline and 0.01% Triton-X 100 detergent to remove any biomass.^20^ Genomic DNA was extracted from the resulting pelleted biomass using the DNeasy PowerSoil Pro Kit (QIAGEN, Hilden, Germany). Field controls and non-template controls containing only chemical reagents were processed in the same manner as samples. DNA concentrations were quantified using a Qubit fluorometer (ThermoFisher Scientific, Waltham, Massachusetts, USA), and samples were analyzed for the presence of *Coccidioides* DNA using a quantitative PCR (qPCR) assay run for 40 cycles.^21^ A threshold for positivity was determined based on the cycle threshold (Ct) value of the field controls, and samples were considered positive for *Coccidioides* spp. if at least 3 out of 4 replicate wells showed DNA amplification at fewer cycles than the threshold, following prior work.^12^

### Evaporative cooler data

Field measurements of evaporative cooler use and performance were taken concurrently with filter installation and/or removal. For each evaporative cooler, data were collected on the supply outlet area (m^2^), the air velocity (m/s) leaving the supply outlet, runtime (min), and filter installation and removal dates.^18^ Supply airflow rates for each evaporative cooler were calculated based on measured duct area and cross-sectional supply air velocity. Where supply airflow measurements were taken upon both filter installation and filter removal (n = 17), the airflow rate was averaged across both timepoints. Where measurements were only taken at a single timepoint (n = 4; 2 installation and 2 removal), the flow velocity was assumed to be the same at both timepoints. While most evaporative coolers had multiple fan speed settings, airflow measurements were only taken at a single setting, corresponding to the speed that study participants had previously set. Binary runtime data (fan on/off) were calculated using power draw measurements collected at 1-minute increments for 19/21 evaporative coolers over the entire installation period. For one evaporative cooler, runtime was estimated at 10-minute increments using relative humidity data (see Wang et al. 2026 for estimation method),^18^ and assumed to be on or off for the entire 10-minute period for analysis purposes. One filter sample was excluded from models that examined runtime or air volume as a predictor of *Coccidioides* presence due to lack of available data. Most evaporative coolers were outfitted with multiple (i.e., 2-6) HVAC filters side by side to cover the entire cooler’s air intake area, depending on the cooler’s size and filter dimensions, but only one filter per evaporative cooler was analyzed for metals and *Coccidioides* spp. DNA.

### Analysis of metals on filters

Subsamples of 20 filters and of two field controls were removed and analyzed via inductively coupled plasma mass spectrometry (ICP-MS) for mass (in mg) of magnesium (Mg), calcium-43 (Ca-43), calcium-44 (Ca-44), chromium (Cr), manganese (Mn), and iron (Fe). Sample preparation and analytical details are described elsewhere.^22^ The average metal masses measured on the amount of material subsampled were scaled up to estimate the mass of metals on the entire filter area, under the assumption that the filter was evenly inundated across the entire area. The filter without associated metals data was excluded from analyses using these data.

### Statistical analysis

*Coccidioides* positivity rate, qPCR Ct values, evaporative cooler usage, total volume of air pulled through each evaporative cooler, and metal masses across samples and locations were analyzed as follows. Censored univariate linear regression models were used to estimate the effect on Ct value of the cumulative volume of air passed through the evaporative cooler intakes, the measured mass of each metal, home type, location (city), and runtime using the R package VGAM,^23^ treating the outcome as a right-censored variable with Ct threshold determined as described in the Results section. The effects of those factors on *Coccidioides* DNA presence/absence were assessed using Firth’s bias-reduced univariate logistic regression with the R package logistf.^24–26^ The effects of location, evaporative cooler runtime, and total air volume on metals masses were analyzed as a secondary outcome using linear regression. All statistical analyses were conducted in R version 4.5.1.

## Results

*Coccidioides* spp. DNA was detected on 19 of 21 air filter samples (90.5%), with an average Ct value of 32.81 (+/-SD 3.94; range: 24.82 to 36.73) across all positive samples (Table 1, Figure 2). The Ct threshold determining the presence of *Coccidioides* was set based on the average Ct of the field controls (average Ct: 37.5; SD: 0.2). A threshold of 37 was selected, representing the lowest Ct value of the field controls minus one standard deviation, rounded to the nearest integer. This threshold was lower than Ct values for the non-template controls, which never returned Ct values below 40. The two field controls analyzed for metals contained average levels of Mg, Ca-43, Ca-44, Mn, and Fe that were approximately 4-16 times lower than the mean sample values (Figure S1).

*Coccidioides* presence was not significantly correlated with any of the variables examined via logistic regression (Table S1-S3). *Coccidioides*-negative samples had 2-5 times lower average metal masses, 3.6 times lower total air volume, and 4.2 times fewer hours of runtime than positive samples, but these differences were not statistically significant (Figures S1 and S2, Table S1). Sample Ct values were not significantly correlated with any of the variables examined using linear regression (Tables S4-S6). Fe was the only metal whose mass on filters varied significantly by location, with Coalinga samples having the highest average Fe values (p < 0.05; Figure S3). Fe mass was also positively correlated with air volume and evaporative cooler runtime (p-values < 0.05; R^2^ = 0.33 and 0.27, respectively; Figure S4), and Cr mass and Mg mass were positively correlated with runtime (p-values < 0.05; R^2^ = 0.23 and 0.25, respectively; Figure S4).

**Table 1.** Filter characteristics summarized by sample location (city) and overall. Mean (+/-standard deviation) is reported for Ct value, evaporative cooler usage, percent of time evaporative cooler was on, total installation time, total volume of air pulled through evaporative coolers over the study period, and masses (in mg) of magnesium, calcium-43, calcium-44, manganese, chromium, and iron. *Note:* For Lost Hills, evaporative cooler usage data were only available for 1 of 2 filters.

| **Location** | **Percent *Coccidioides*-positive (n)** | **qPCR Ct value** | **Evaporative cooler usage, hrs** | **Percent time running** | **Total installation time, hrs** | **Total air volume, m<sup>3</sup>** | **Mg, mg** | **Ca-43, mg** | **Ca-44, mg** | **Mn, mg** | **Cr, mg** | **Fe, mg** |
|---|---|---|---|---|---|---|---|---|---|---|---|---|
| Arvin | 100% (4/4) | 32.91 (3.53) | 672.67 (103.40) | 42.13 (3.62) | 1611.54 (308.46) | 1.60e+06 (4.20e+05) | 22.72 (19.15) | 5.34 (4.51) | 9.86 (8.57) | 1.42 (1.25) | 0.10 (0.09) | 51.92 (42.78) |
| Bakersfield | 100% (2/2) | 32.88 (0.53) | 238.09 (286.63) | 15.76 (13.37) | 1154.65 (838.72) | 4.32e+05 (4.68e+05) | 19.78 (24.81) | 5.33 (6.33) | 8.78 (10.42) | 1.08 (1.33) | 0.07 (0.09) | 44.58 (53.99) |
| Coalinga | 100% (8/8) | 32.07 (4.94) | 744.29 (423.06) | 44.95 (19.59) | 1568.95 (558.37) | 1.88e+06 (1.42e+06) | 54.64 (33.21) | 10.31 (6.22) | 18.16 (11.17) | 2.94 (1.60) | 0.25 (0.14) | 125.79 (55.15) |
| Lamont | 60% (3/5) | 32.02 (4.20) | 224.14 (262.84) | 18.83 (12.24) | 947.77 (701.78) | 3.03e+05 (2.67e+05) | 12.43 (13.66) | 3.00 (3.10) | 5.26 (5.49) | 0.93 (0.84) | 0.09 (0.08) | 33.89 (30.27) |
| Lost Hills | 100% (2/2) | 36.69 (0.06) | 34.70 (NA) | 8.11 (NA) | 428.02 (NA) | 8.32e+04 (NA) | 22.51 (8.65) | 8.02 (4.72) | 14.11 (7.93) | 1.09 (0.50) | 0.14 (0.01) | 43.44 (22.96) |
| Overall | 90.48% (19/21) | 32.81 (3.94) | 513.83 (395.40) | 33.10 (19.46) | 1323.69 (629.11) | 1.20e+06 (1.17e+06) | 32.60 (29.59) | 7.01 (5.60) | 12.34 (9.96) | 1.84 (1.49) | 0.16 (0.12) | 75.38 (59.20) |

**Figure 2.**
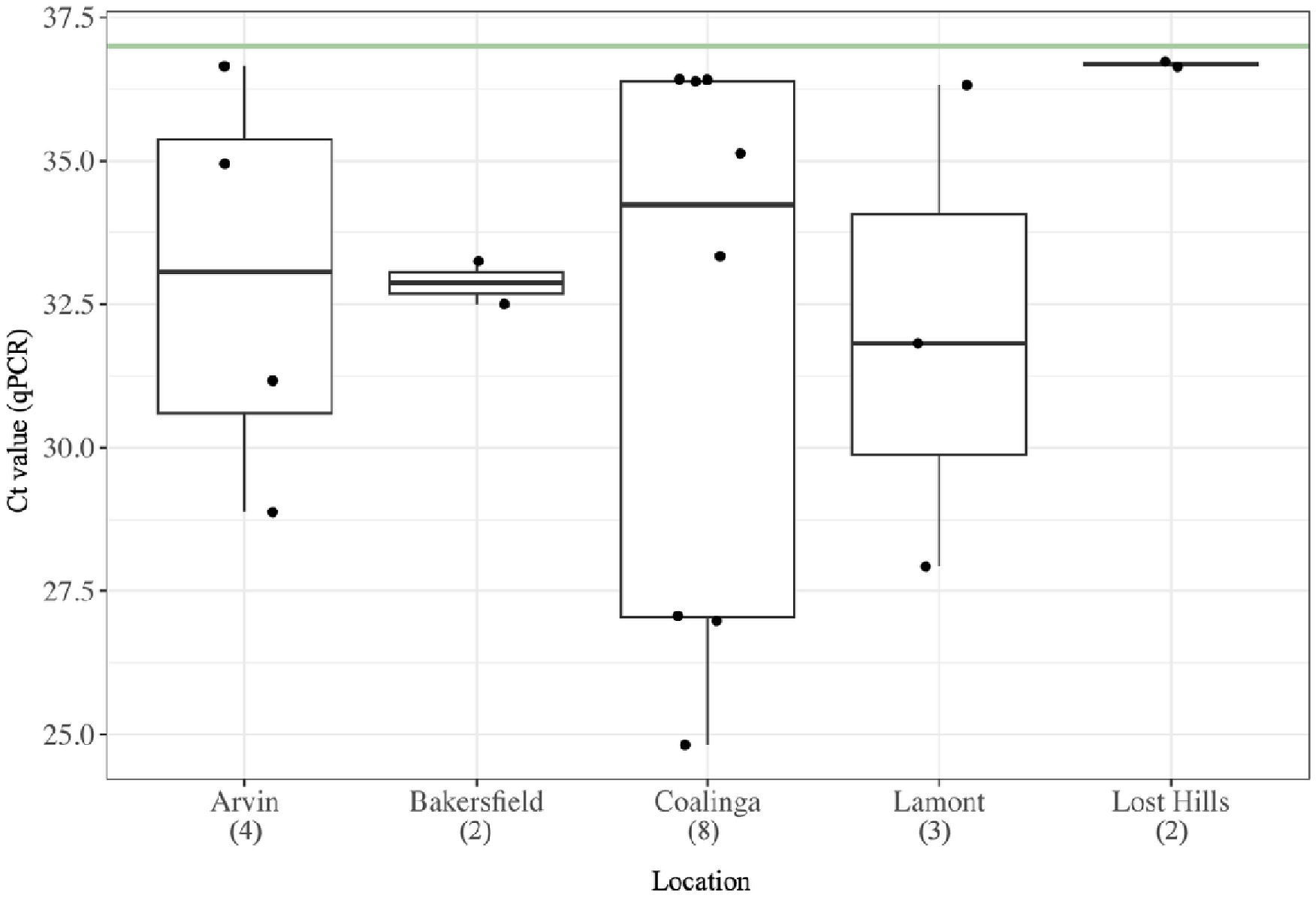
Box and whisker plots showing the distribution of qPCR Ct values for all filters, grouped by location (city in which the filter was deployed). Each point represents an individual filter sample. Samples that had no Ct value (i.e., no target DNA was amplified by qPCR cycle 40) are not shown (n = 2, both from Lamont). A higher Ct value indicates a lower concentration of the target DNA in the sample. The green line denotes the threshold (37) for *Coccidioides* positivity as determined based on the field controls.

## Discussion

We analyzed 21 HVAC filters that were installed during July–October 2023 on the outdoor air intakes of evaporative coolers attached to homes in the southern San Joaquin Valley, California, a highly endemic region for coccidioidomycosis. We detected the presence of *Coccidioides* spp. DNA on nearly every sample (19/21). By comparison, recent ambient air sampling efforts for *C. immitis* in the SJV region found molecular evidence of the pathogen in <5% of samples using airborne samplers or passive settlement of dust.^11,12^ Filters analyzed in the present study were deployed for longer periods when compared with other recent studies on the airborne detection of *C. immitis* (e.g., passive sampling for 1 month^12^ or low-volume active filtration for 20 minutes,^11^ compared to active filtration for 2+ months in our study).

Seasonal and long-term climate factors may have played a role in our high detection rate. Our sampling period largely overlapped that of peak exposures to *C. immitis* in California (July-September).^27^ Prior work has found that large increases in cases tend to occur in the first two years following the end of drought^28^, and that the seasonality of the disease is more pronounced following the end of a drought.^27^ The year that we sampled (2023) followed the end of a multi-year drought in California, and in 2023, the state saw a near-record high of 9,054 coccidioidomycosis cases.^29^ Thus, the conditions during our sampling period may have been conducive to higher concentrations of airborne *Coccidioides*, potentially yielding a higher probability of pathogen entrainment on filters and subsequent detection.

Residential evaporative coolers have been demonstrated to draw other ambient air pollutants such as PM_10_ and PM_2.5_ directly indoors when no supplemental filtration measures are present.^22,30^ Thus it is possible that occupants of homes that use evaporative coolers may also be at risk of exposure to *Coccidioides* arthroconidia indoors. Prior work demonstrated the efficacy of filters on evaporative coolers in decreasing indoor/outdoor ratios of PM_10-2.5_.^22^ Researchers observed a 15% decrease in indoor/outdoor PM ratios in homes with filters installed on evaporative coolers compared to those without filters, with a more pronounced reduction (25%) for homes that used their evaporative cooler more frequently (i.e., for >15% of the study period).^22^ A single *Coccidioides* arthroconidia is approximately 2-5 µm in size,^31^ and there is evidence that aerosolized *Coccidioides* is associated with the dust fraction and crustal minerals in PM_10_.^32,33^ MERV 13 filters, which are rated to have removal efficiency over 90% for larger size fractions of PM_10_ (i.e., above 2.5 µm),^34^ could feasibly also capture *Coccidioides* spores. While *Coccidioides* spp. was detected across most of our filter samples, we were unable to directly test the hypothesis that residential evaporative coolers drawing in unfiltered air may pose a significant indoor exposure risk for *Coccidioides*. Future work to advance this line of research could include collecting and analyzing indoor air samples for *Coccidioides* in relevant geographic regions and testing the efficacy of air filtration interventions in removing fungal spores from the air.

Neither *Coccidioides* spp. presence nor relative DNA quantity was associated with any of the variables examined, including the total volume of air pulled through evaporative coolers, the measured masses of six soil-borne metals (Fe, Mg, Ca-43, Ca-44, Cr, and Mn), or the sampling location by city. The absence of detected associations is likely due in part to our small sample size and having only two *Coccidioides*-negative samples for comparison. In contrast, Fe (the most abundant metal on the filters) was significantly correlated with air volumes, suggesting a continuous presence of airborne Fe particles over the sampling period. It is possible that *Coccidioides* spp. accumulated on the filters during a brief atmospheric event at some point during the 2.5-month runtime over which PM was collected. In this case, the presence of *Coccidioides* spp. would not correlate with total air volume or accumulation of metals over this period. Although not significant, the two evaporative coolers with *Coccidioides*-negative filters had lower runtimes and therefore pulled through less air volume over the study period. These two samples also averaged 2–5 times lower metals masses than the average for the *Coccidioides*-positive filters, although this difference was not statistically significant (Figure S1).

To our knowledge, this is the first study to explore the possibility of indoor exposure to *Coccidioides* spp. arthroconidia in residential environments. Taken with evidence from other studies that filters attached to evaporative coolers can provide a protective effect against exposure to particulate matter, and that *Coccidioides* is associated with crustal material and fine mineral dust in the air,^32,33^ it is possible that the filters we analyzed trapped *Coccidioides* spores that may otherwise have entered homes. Further testing of residential and commercial HVAC filters in the SJV and other regions with high coccidioidomycosis case rates may provide new insights into local sources of exposure risk and corresponding exposure prevention measures, such as indoor air filtration.

## Supporting Information

Distributions of metal masses on filters and evaporative cooler air volume stratified by *Coccidioides* status and by location, linear correlations between metals and evaporative cooler air volume and runtime, and tables of univariate regression model results (DOCX).

## Acknowledgements

This research was funded in part by the National Institute of Allergy and Infectious Diseases of the National Institutes of Health under award no. R01AI148336. The content is solely the responsibility of the authors and does not necessarily represent the official views of the National Institutes of Health. This paper was developed in part under Assistance Agreement No. R84024201 awarded by the U.S. Environmental Protection Agency to the Public Health Institute. It has not been formally reviewed by EPA. The views expressed in this document are solely those of the authors and do not necessarily reflect those of the Agency. EPA does not endorse any products or commercial services mentioned in this paper. The findings and conclusions in this article are those of the authors and do not necessarily represent the views or opinions of the California Department of Public Health or the California Health and Human Services Agency.

Thank you to all participants and community partners in the FRESSCA study.

## Notes

### Competing Interest Statement

The authors have declared no competing interest.

