## Supplemental Information for "Detection of *Coccidioides* spp. on air filters installed on residential evaporative cooler intakes in the southern San Joaquin Valley, California"

jvr@berkeley.edu

(510) 643-8900

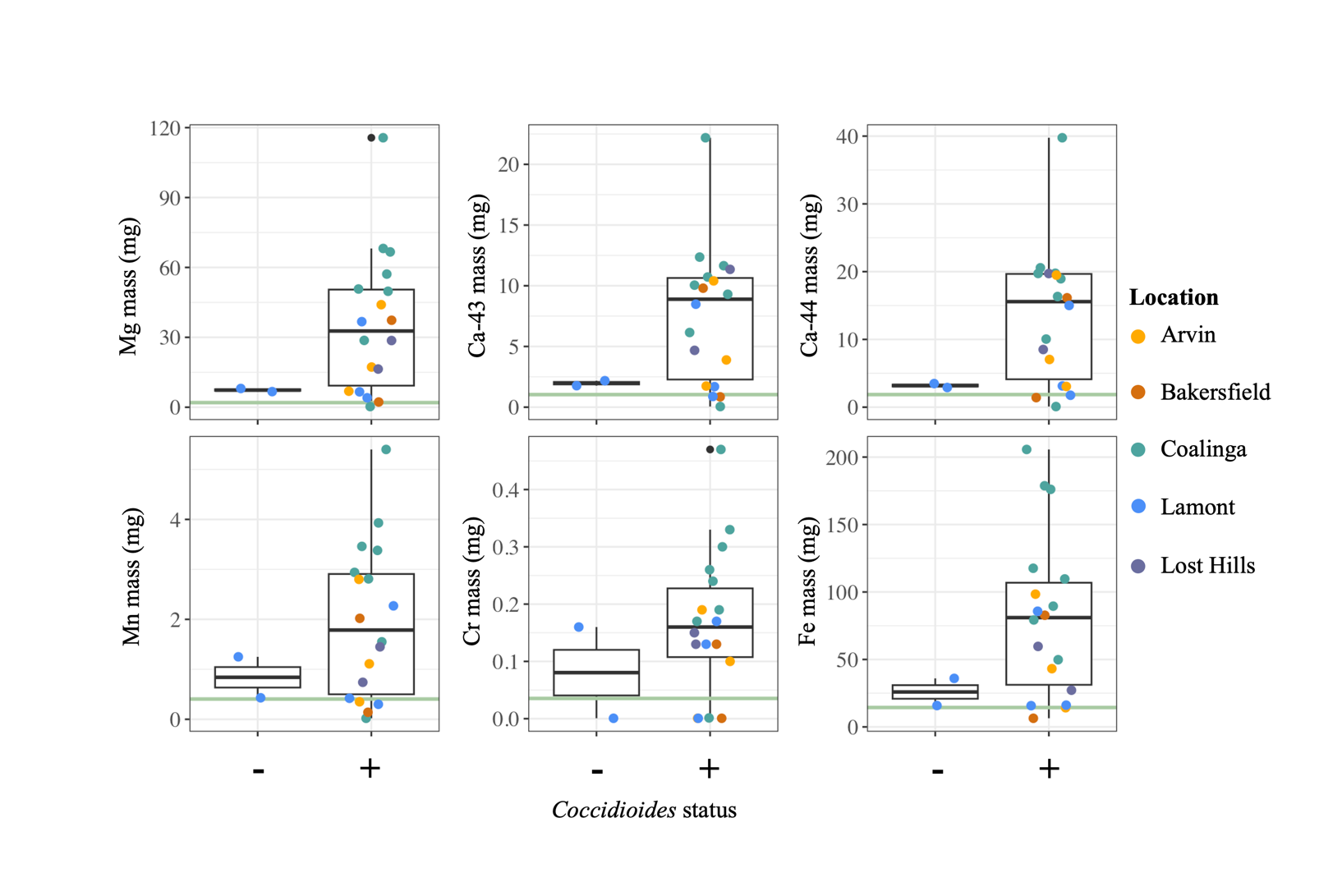

**Figure S1.** Box and whisker plots showing the distribution of masses (in mg) of six different metals (magnesium, calcium-43, calcium-44, manganese, chromium, and iron) for Coccidioides-negative samples (n = 2) and Coccidioides-positive samples (n = 19). Each point represents an individual sample, and samples are colored based on the city in which they were deployed. The green lines denote the average mass of each metal detected on the field controls that were analyzed for metals content (n = 2).

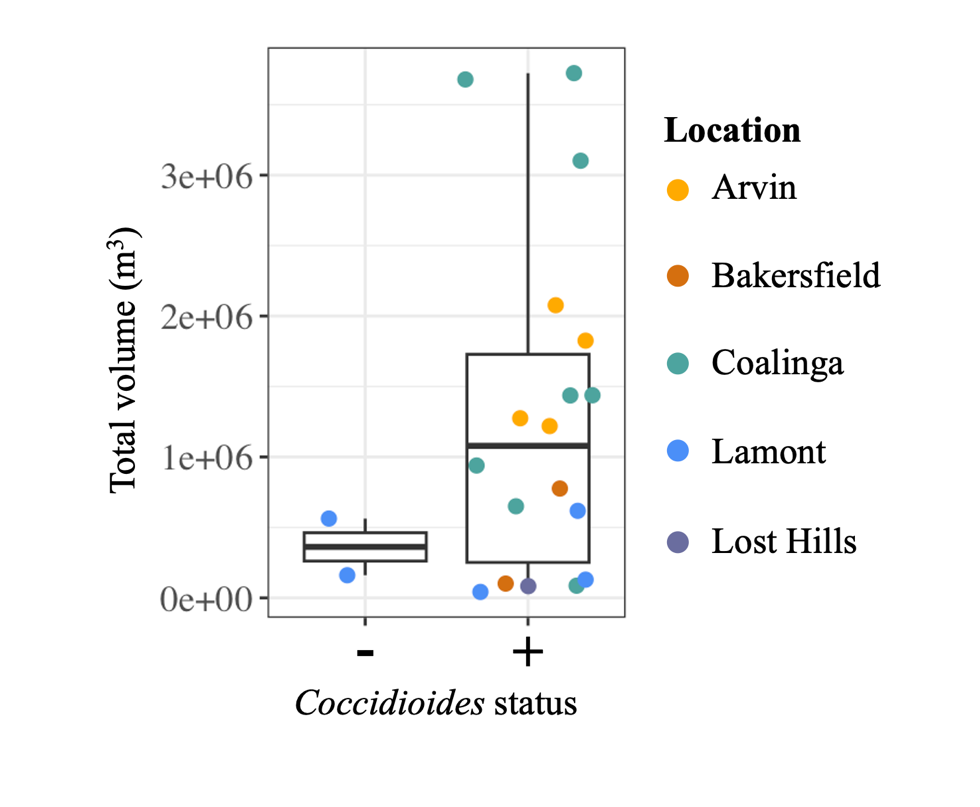

**Figure S2.** Box and whisker plot showing the total air volume filtered (in m^3^) for Coccidioides-negative samples (n = 2) and Coccidioides-positive samples (n = 19). Each point represents an individual sample, and samples are colored based on the city in which they were deployed.

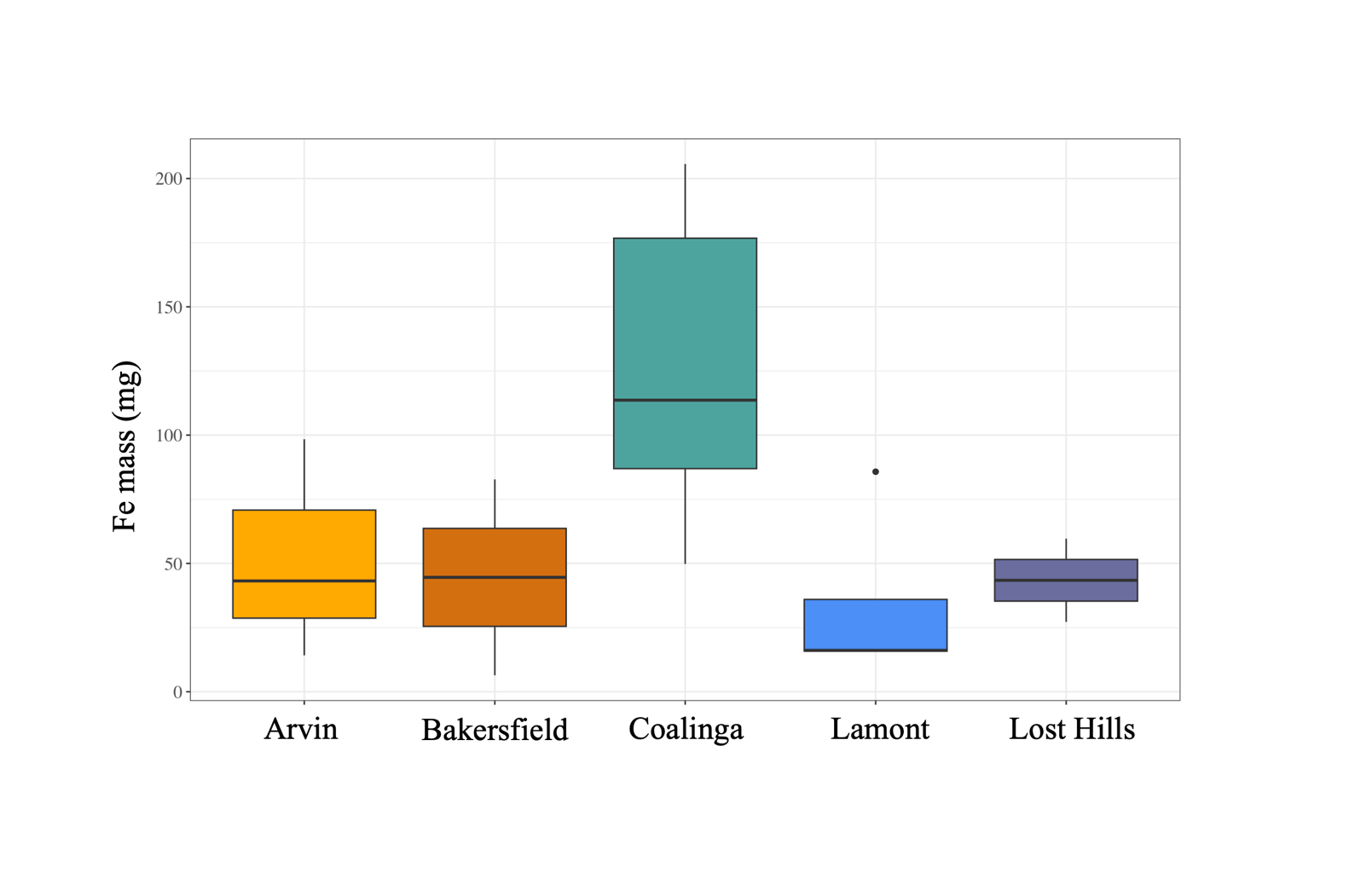

**Figure S3.** Box and whisker plot showing the distribution of iron (Fe) mass (in mg) found on the filters, grouped and color coded by city.

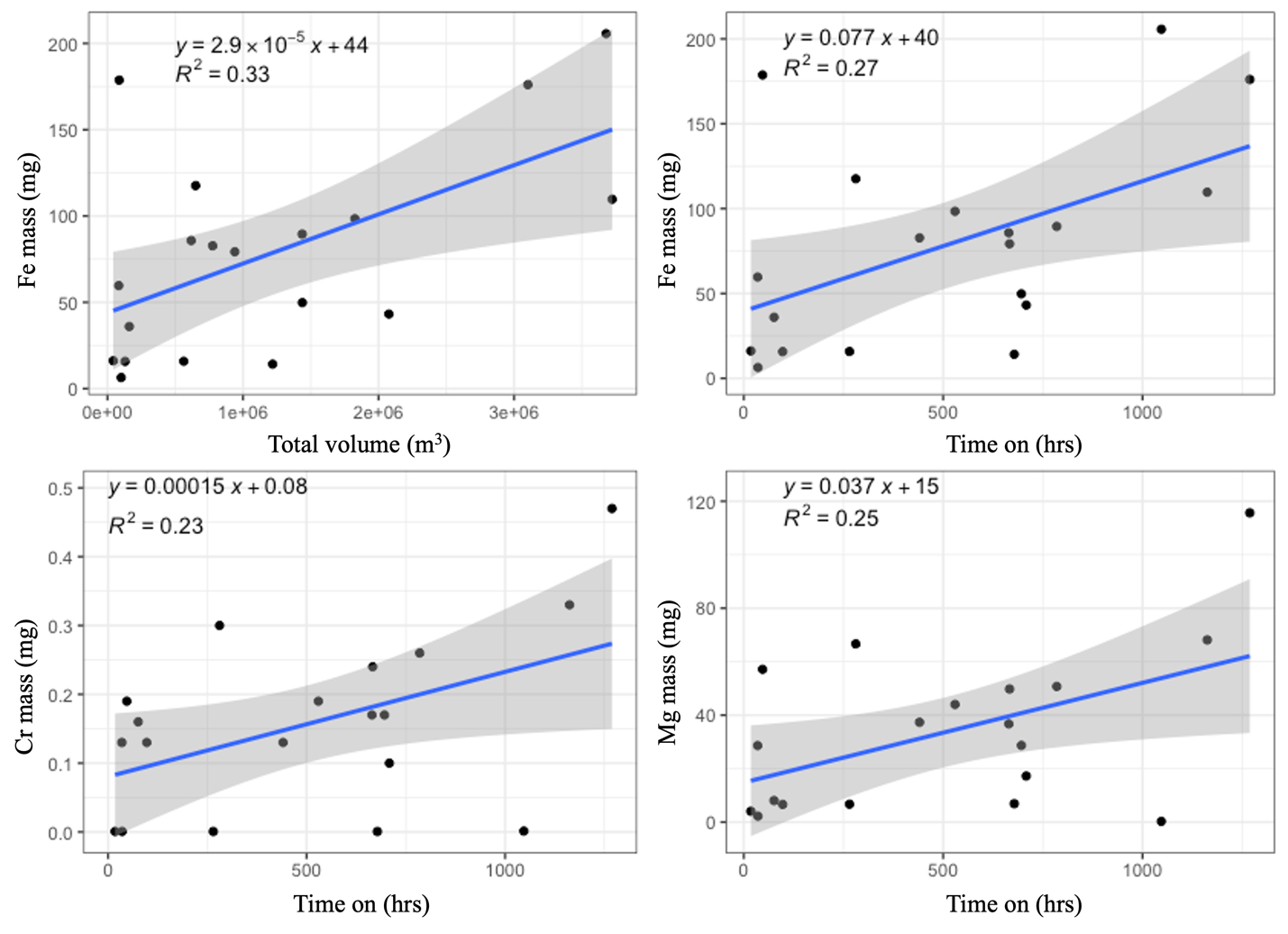

**Figure S4.** Scatterplots and linear regression lines showing the correlation between total air volume and Fe mass (top left) and evaporative cooler runtime and Fe mass (top right), Cr mass (bottom left), and Mg mass (bottom right).

**Table S1.** Results of the univariate logistic regression models for all primary variables of interest. Each line of the table shows the outcome of a different model regressing the predictor variable against Coccidioides positivity.

| **Predictor** | **Odds Ratio** | **2.5% CI** | **97.5% CI** | **Std. Error** | **P value** |
| --- | --- | --- | --- | --- | --- |
| Total volume | 1.00 | 1.00 | 1.00 | 0.00 | 0.45 |
| Mg mass | 1.04 | 0.98 | 1.24 | 0.04 | 0.28 |
| Ca-43 mass | 1.22 | 0.91 | 2.37 | 0.17 | 0.23 |
| Ca-44 mass | 1.13 | 0.95 | 1.70 | 0.10 | 0.22 |
| Cr mass | 99.37 | 0.00 | 2.15E+9 | 5.93 | 0.47 |
| Mn mass | 1.51 | 0.60 | 8.50 | 0.52 | 0.43 |
| Fe mass | 1.02 | 0.99 | 1.09 | 0.02 | 0.30 |
| Minutes on | 1.00 | 1.00 | 1.00 | 0.00 | 0.25 |
| Prop time on | 147.35 | 0.07 | 1.95E+8 | 4.29 | 0.23 |
| Time installed | 1.00 | 1.00 | 1.00 | 0.00 | 0.54 |

**Table S2.** Results for the univariate logistic regression model examining location as a predictor of Coccidioides positivity, with Arvin as the baseline.

| **Predictor** | **Odds Ratio** | **2.5% CI** | **97.5% CI** | **Std. Error** | **P value** |
| --- | --- | --- | --- | --- | --- |
| Bakersfield | 0.56 | 0.00 | 119.00 | 2.15 | 0.79 |
| Coalinga | 1.89 | 0.01 | 379.37 | 2.08 | 0.76 |
| Lamont | 0.16 | 0.00 | 2.8 | 1.71 | 0.22 |
| Lost Hills | 0.56 | 0.00 | 119.00 | 2.15 | 0.79 |

**Table S3.** Results for the univariate logistic regression model examining home type as a predictor of Coccidioides positivity, with detached single-family home as the baseline.

| **Predictor** | **Odds Ratio** | **2.5% CI** | **97.5% CI** | **Std. Error** | **P value** |
| --- | --- | --- | --- | --- | --- |
| Manufactured home | 0.89 | 0.01 | 14.79 | 1.66 | 0.94 |
| Multi-unit building | 0.43 | 0 | 98.78 | 2.23 | 0.71 |

**Table S4.** Results for the censored univariate linear regression models for all primary variables of interest. Each line of the table shows the outcome of a different model regressing the predictor variable against Ct value.

| **Predictor** | **Estimate** | **2.5% CI** | **97.5% CI** | **Std. Error** | **z value** | **Pr(>\|z\|)** |
| --- | --- | --- | --- | --- | --- | --- |
| Total volume | 0.00 | 0.00 | 0.00 | 0.00 | 0.94 | 0.35 |
| Mg mass | -0.03 | -0.09 | 0.04 | 0.03 | -0.83 | 0.40 |
| Ca-43 mass | -0.11 | -0.46 | 0.23 | 0.18 | -0.64 | 0.52 |
| Ca-44 mass | -0.07 | -0.26 | 0.12 | 0.10 | -0.71 | 0.48 |
| Cr mass | -2.23 | -17.88 | 13.42 | 7.99 | -0.28 | 0.78 |
| Mn mass | -0.76 | -2.03 | 0.50 | 0.64 | -1.18 | 0.24 |
| Fe mass | -0.02 | -0.05 | 0.01 | 0.02 | -1.37 | 0.17 |
| Minutes on | 0.00 | 0.00 | 0.00 | 0.00 | 1.17 | 0.24 |
| Prop time on | 3.37 | -6.38 | 13.11 | 4.97 | 0.68 | 0.50 |
| Time installed | 0.00 | 0.00 | 0.00 | 0.00 | 1.31 | 0.19 |

**Table S5.** Results for the censored univariate linear regression model examining location as a predictor of Ct value, with Arvin as the baseline.

| **Predictor** | **Estimate** | **2.5% CI** | **97.5% CI** | **Std. Error** | **z value** | **Pr(>\|z\|)** |
| --- | --- | --- | --- | --- | --- | --- |
| Bakersfield | -0.04 | -6.74 | 6.67 | 3.42 | -0.01 | 0.99 |
| Coalinga | -0.84 | -5.58 | 3.89 | 2.42 | -0.35 | 0.73 |
| Lamont | 2.10 | -3.17 | 7.36 | 2.68 | 0.78 | 0.43 |
| Lost Hills | 3.77 | -3.28 | 10.83 | 3.60 | 1.05 | 0.29 |

**Table S6.** Results for the censored univariate linear regression model examining home type as a predictor of Ct value, with detached single-family home as the baseline.

| **Predictor** | **Estimate** | **2.5% CI** | **97.5% CI** | **Std. Error** | **z value** | **Pr(>\|z\|)** |
| --- | --- | --- | --- | --- | --- | --- |
| Manufactured home | -3.79 | -8.90 | 1.33 | 2.61 | -1.45 | 0.15 |
| Multi-unit building | -1.59 | -10.82 | 7.65 | 4.71 | -0.34 | 0.74 |
